# A Four-Variable Gene Regulatory Network Model of FLI1 Activation Timing in Megakaryocyte-Erythroid Fate Choice

**DOI:** 10.64898/2026.12.18.775208

**Authors:** Yuanxiao Gao, Leijing Qiu, Tian Zhang

## Abstract

Haematopoietic stem cells (HSCs) generate megakaryocytes and erythrocytes through a megakaryocyte–erythroid (M/E) fate decision regulated by the transcription factors GATA2, PU.1, GATA1, and FLI1. M and E states can be classified from their transcription-factor profiles, but bulk and static single-cell measurements do not determine the order in which these regulators act. In particular, it remains unclear whether FLI1 is activated early through GATA2, later through GATA1, or through a combination of both inputs. To distinguish these temporal activation histories, we developed a minimal four-variable ordinary differential equation model and constructed five candidate models representing different activation orders. After identifying parameter ranges in which each of the five models produced stable M/E states, we quantified parameter effects by Sobol sensitivity analysis and compared the models using full four-variable simulations and stage-specific perturbations. Across the sampled parameter space, all five models generated stable M/E states, and differences among them were limited. Nevertheless, the model with early GATA2-dependent FLI1 activation exhibited a lower FLI1 commitment threshold, whereas the joint GATA2/GATA1-dependent model covered the largest M/E-feasible parameter region. These results indicate that the M/E phenotype alone does not uniquely identify the FLI1 activation history. The model provides a quantitative basis for interpreting time-resolved single-cell data and for designing experiments to resolve the timing of FLI1 activation.

## Introduction

Haematopoietic stem cells (HSCs) maintain blood production through self-renewal and differentiation. The megakaryocyte–erythroid progenitor (MEP) is a major branch point in this process and gives rise to megakaryocytes and erythrocytes[1, 2]. Conventional haematopoietic hierarchies were defined mainly from sorted progenitor populations, but single-cell transcriptomic and proteomic studies have shown that haematopoietic stem and progenitor cell (HSPC) populations are heterogeneous and that lineage transitions can be continuous rather than sharply separated [3– 5]. Single-cell maps of human HSPCs identify a distinct megakaryocyte–erythroid differentiation trajectory among the major HSPC-derived lineages[4]. Cells on this trajectory can be classified as megakaryocyte (M) or erythrocyte (E) according to their terminal transcription-factor profile, but the regulatory sequence that produced that profile is not evident from the endpoint alone.

The M/E decision is regulated by GATA2, PU.1, GATA1, and FLI1. GATA2 is expressed in early progenitors, whereas GATA1 increases during megakaryocyte and erythroid maturation. During erythroid differentiation, GATA1 replaces GATA2 at many shared GATA-binding sites, a process referred to as the GATA-factor switch [6–8]. PU.1 and GATA1 inhibit each other and support alternative myeloid and erythroid states [9–11]. Models of this mutual inhibition show that the PU.1–GATA1 circuit can produce two stable states[12]. FLI1 is required for megakaryocyte development, but its position in the upstream regulatory sequence is less clear. Evidence for an early role comes from the transition from common myeloid progenitors (CMPs) to MEPs. In the classical hierarchy, CMPs precede MEPs, yet FLI1 transcripts are already detectable in a subset of CMPs, whereas classical MEPs do not uniformly express megakaryocyte-associated genes[1, 13]. Evidence for a later role comes from the stage at which GATA1 increases. At this stage, GATA1 and FLI1 co-occupy megakaryocyte regulatory regions and cooperate in activating megakaryocyte genes [14, 15]. FLI1 also suppresses erythroid differentiation, consistent with a role in directing cells away from the erythroid fate[16, 17]. Thus, FLI1 can already be present in an early CMP population and later cooperate with GATA1 during megakaryocyte commitment. These observations support both early GATA2-linked FLI1 expression[18] and a later GATA1-linked role, but they do not establish whether GATA2 initiates FLI1 expression or whether GATA1 induction is required before FLI1 appears.

Determining when FLI1 is activated relative to the GATA2-to-GATA1 transition is difficult with current experimental approaches. Bulk measurements pool cells at different stages of differentiation. An average FLI1 signal can therefore reflect uniform expression across many cells or high expression in a small subset, but it cannot establish whether GATA2 or GATA1 rises before FLI1 within the same cell[1, 2]. Single-cell RNA sequencing resolves individual cell states, but each cell is measured only once. Temporal order must therefore be inferred through pseudotime or related trajectory methods, which depend on modeling assumptions and do not by themselves establish causal direction [3, 4, 19–21]. Cell-to-cell variation in transcription-factor abundance can also bias lineage choice and complicates the inference of a single temporal sequence from population-averaged data[22, 23]. Collectively, these limitations mean that current experimental data cannot establish whether GATA2 initiates FLI1 expression in CMPs or whether GATA1-dependent commitment must occur before FLI1 appears. This unresolved temporal relationship motivates a model that can compare the competing activation sequences under identical assumptions.

To determine whether FLI1 is activated early by GATA2, later by GATA1, or through a combination of both inputs, we constructed a four-variable ordinary differential equation model containing GATA2, PU.1, GATA1, and FLI1. We considered five candidate models, each representing a distinct temporal activation sequence: GATA2-dependent, GATA1-dependent, additive, joint GATA2/GATA1-dependent, and GATA2 priming followed by GATA1-dependent enhancement. Each model was first tested for FLI1 bistability and its ability to produce both M and E states. The surviving models were then compared with respect to the FLI1 commitment threshold, the stability of the mature M state, and the response to perturbations before and after commitment. We used steady-state analysis, parameter-space screening, and Sobol sensitivity analysis to compare the candidate models. We then simulated the complete four-variable system and applied stage-specific pulses to examine their dynamic and perturbation responses. These analyses test whether distinct FLI1 activation histories can produce the same M/E phenotype and whether dynamic measurements can distinguish them. This study aims to determine when FLI1 activation occurs during HSC/MEP differentiation and whether the resulting M/E phenotype is sufficient to identify its upstream activator.

## Model

To examine this temporal question, we organize the model into three steps. First, we summarize the biological evidence for the regulatory interactions among GATA2, PU.1, GATA1, and FLI1. Second, we translate these interactions into ordinary differential equations and define five candidate mechanisms for FLI1 activation. Third, we specify the M/E classification criteria and the parameter values, evidence, and ranges used in the analysis. In this framework, stable expression profiles are interpreted as attractors separated by bifurcations or landscape barriers[24–27].

### Biological evidence for the regulatory interactions

The model is based on the regulatory network topology shown in Figure 1. This topology was assembled from previous experimental studies of haematopoietic and megakaryocyte differentiation; interactions without direct experimental support are identified explicitly as modelling assumptions below. GATA2 activates GATA1, whereas GATA1 represses GATA2, providing the reciprocal GATA-factor switch that accompanies erythroid commitment [6, 7]. GATA1 and PU.1 antagonize one another, separating erythroid and myeloid programmes [9, 10]. GATA2 additionally suppresses PU.1, maintaining the early GATA2-high progenitor state [6, 10]. GATA1 and FLI1 can also co-occupy megakaryocyte regulatory regions and cooperate in activating megakaryocyte genes [14, 15]. FLI1 is treated as downstream because the present study concerns its activation route; feedback from FLI1 to *G*_2_, *P* , or *G*_1_ is therefore not included.

**Figure 1:**
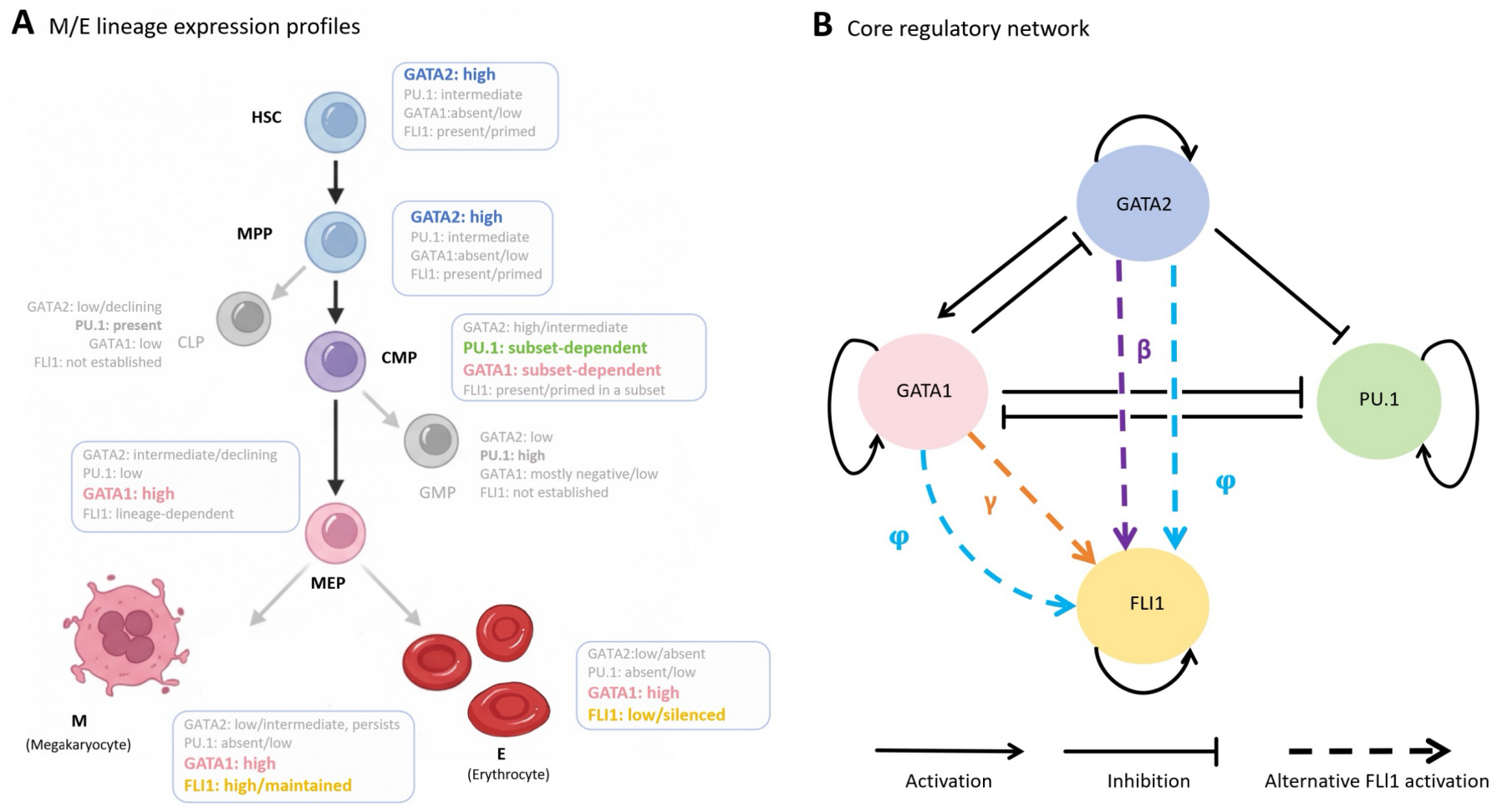
Cell-state expression profiles and core regulatory network. (A) Qualitative expression profiles along the haematopoietic lineage from HSC to megakaryocyte (MK) and erythrocyte (E). CLP, common lymphoid progenitor; GMP, granulocyte-monocyte progenitor; MPP, multipotent progenitor. CMPs are heterogeneous: PU.1 is higher in the myeloid-like subset and GATA1 is higher in the MEP-like subset. FLI1 is present or primed in early progenitors, maintained in MK, and silenced in E. (B) Core regulatory network. Circular arrows denote self-activation.

All four factors include a self-activation term in the model. Previous studies provide evidence for positive-feedback regulation within the GATA circuit [6, 7], whereas the PU.1 self-activation loop is retained as a modelling assumption rather than an experimentally established interaction. The necessity of FLI1 self-activation for the present M/E classification is tested explicitly in Supplementary Section S2. All four factors also undergo basal protein removal in the model. The rates 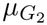 , *µ*_*P*_ , 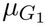 , and *µ*_*F*_ were informed by published half-life estimates and treated as literature-derived constraints rather than measurements from one matched cell system. PU.1 turnover is particularly context dependent, with reported half-lives ranging from approximately 5.5 h in splenocytes to approximately 70 h in early haematopoietic progenitors [28, 29]. In addition to its basal removal, the PU.1 equation contains the term *δ*_*P*_*P* to represent additional degradation and cell-cycle dilution during commitment. Its total removal coefficient is therefore *µ*_*P*_ + *δ*_*P*_ . Because *δ*_*P*_ does not describe a gene-regulatory interaction, its rationale and operational range are given in Supplementary Section S1.

### Model equations

Let *c*_*i*_(*t*) be the nuclear protein concentration of factor *i ∈* {*G*_2_, *P, G*_1_, *F*}, and let 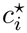 be a factor-specific high-expression reference concentration based on stage-specific nuclear protein copy numbers from quantitative proteomics [19]. We use the normalized variable

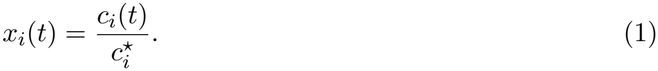

Using a different reference concentration for each factor places the four variables on a common dimensionless scale. Thus, *x*_*i*_ = 1 denotes the reference level for factor *i*, not an equal absolute concentration across factors.

For a representative factor activated by itself and repressed by factor *j*, the normalized balance is

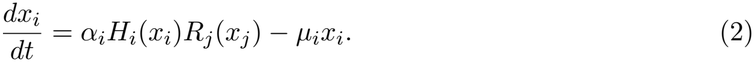

Here *α*_*i*_ is the normalized production capacity, and *µ*_*i*_ is the first-order removal-rate constant, so basal removal of factor *i* is represented by *µ*_*i*_*x*_*i*_. The dimensionless activation and repression responses are

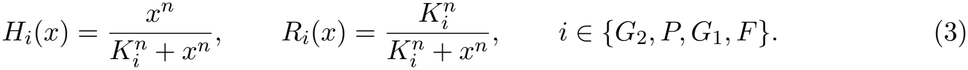

Here *H*_*i*_ and *R*_*i*_ are the activation and repression responses, respectively, *K*_*i*_ is the concentration at which both responses are half-maximal, and all factors use a common Hill coefficient *n*. Using a common coefficient reduces the number of poorly constrained parameters because the available data do not provide factor-specific estimates of response steepness; *n* was varied in the sensitivity analysis. The physical production rate and half-response concentration are divided by 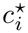, so *α*_*i*_ and *K*_*i*_ have the same interpretation in every model comparison. The dimensional derivation and the parameterization of *α*_*i*_, *K*_*i*_, and 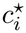 are given in Supplementary Section S1. To simplify notation, the normalized variables 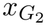, *x*_*P*_ , 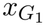, and *x*_*F*_ are written below as *G*_2_, *P* , *G*_1_, and *F* , respectively.

After normalization, the equations for *G*_2_, *P* , and *G*_1_ are

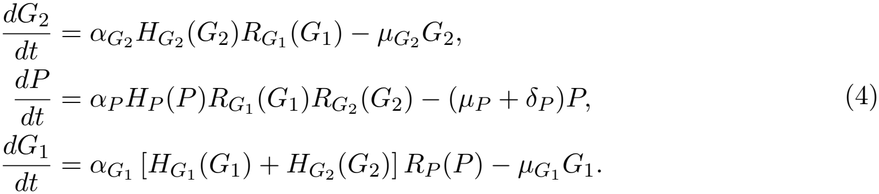

To test alternative temporal orders of FLI1 activation, we describe FLI1 production as self-activation plus three possible upstream inputs:

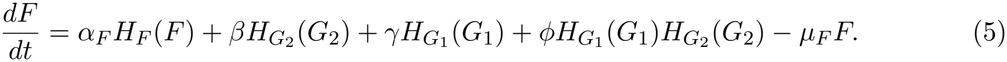

The three pathway terms are nonnegative and share a fixed total strength:

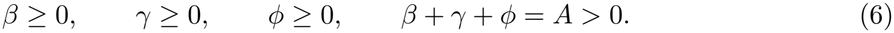

The coefficients *β, γ*, and *ϕ* have units of inverse time and represent independent *G*_2_ activation, independent *G*_1_ activation, and joint GATA2/GATA1-dependent activation, respectively; *A* is their total strength. These terms do not assert that all three routes act simultaneously. They represent possible GATA2-dependent, GATA1-dependent, and cooperative inputs consistent with GATA-FLI1 regulation in megakaryocytic contexts [14, 15]. Because their relative contributions are not established, different allocations of *β, γ*, and *ϕ* define alternative temporal activation models. These models are used to ask whether FLI1 is activated early by GATA2, later by GATA1, or through both inputs. The self-activation term provides memory that can maintain *F* after its activators decline. All rate parameters are nonnegative, with *δ*_*P*_ *≥* 0, and zero pathway coefficients are used only to represent limiting activation mechanisms. We compare five biologically motivated combinations of the three terms (Table 1). The tabulated coefficients are normalized by *A* and are not independent absolute rates. The coefficient vectors used for the five models are listed in Table 1.

**Table 1.** Five temporal activation models for FLI1 under the constraint in Eq. (6). Each mechanism assigns the total pathway strength *A* to one term of Eq. (5) or to two terms in equal halves. The abbreviations are used throughout the text, tables, and figures.

| Model (abbrev.) | (*β*, *γ*, *ϕ*)/*A* | FLI1 drive | Interpretation |
|---|---|---|---|
| GATA2-only (G2-only) | (1, 0, 0) | *βH*<sub>*G*<sub>2</sub></sub>(*G*<sub>2</sub>) | GATA2 alone can activate FLI1 |
| GATA1-only (G1-only) | (0, 1, 0) | *γH*<sub>*G*<sub>1</sub></sub>(*G*<sub>1</sub>) | GATA1 alone can activate FLI1 |
| joint GATA2/GATA1-dependent (AND) | (0, 0, 1) | *ϕH*<sub>*G*<sub>1</sub></sub>*H*<sub>*G*<sub>2</sub></sub> | both GATA2 and GATA1 are required |
| additive (OR) | (1/2, 1/2, 0) | *βH*<sub>*G*<sub>2</sub></sub> + *γH*<sub>*G*<sub>1</sub></sub> | either GATA2 or GATA1 can activate FLI1 |
| GATA2-primed, GATA1-boosted (BOOST) | (1/2, 0, 1/2) | *βH*<sub>*G*<sub>2</sub></sub> + *ϕH*<sub>*G*<sub>1</sub></sub>*H*<sub>*G*<sub>2</sub></sub> | GATA2 is required, and GATA1 enhances activation |

### Cell type definitions

Cell identity in the model is assigned from the relative expression levels of *G*_2_, *P* , *G*_1_, and *F* after each trajectory reaches a stable terminal state. Previous protein-reporter measurements show that HSCs contain intermediate PU.1 and little or no GATA1, whereas MEPs are GATA1-high and PU.1-low [30]. Both megakaryocytes and erythrocytes have low GATA2 and PU.1 and high GATA1 expression [6, 7, 9, 10, 19]. FLI1 further distinguishes the two terminal states: it is associated with the megakaryocyte programme and is low in erythroid cells [14–16].

Each model variable is normalized to its factor-specific reference concentration. We interpret 0 as the lower expression limit and 1 as the reference high-expression level. The normalized values are therefore expected to lie mainly between 0 and 1 (values above 1 are possible when expression exceeds the reference level). These qualitative expression profiles were converted into the dimensionless thresholds listed below. The thresholds were applied only after a trajectory reached a stable terminal state and therefore did not affect the model dynamics.

Because the model variables are dimensionless and the available data define qualitative expression states rather than absolute boundaries, the M/E thresholds are operational cutoffs rather than fitted experimental constants. M and E states are assigned only when all criteria in the table below are satisfied. States with 0.25 *< F <* 0.75, or states that do not satisfy the upstream GATA2, PU.1, or GATA1 conditions, remain unclassified.

| Cell type | *G*<sub>2</sub> | *P* | *G*<sub>1</sub> | *F* |
|---|---|---|---|---|
| Megakaryocyte | ≤ 0.25 | ≤ 0.20 | ≥ 0.50 | ≥ 0.75 |
| Erythrocyte | ≤ 0.25 | ≤ 0.20 | ≥ 0.50 | ≤ 0.25 |

### Parameterization

Parameter values were assembled from published experimental estimates, normalization conventions, and explicitly stated modelling assumptions. The basal removal rates *µ*_*i*_ were derived from reported half-lives, and the reference concentrations 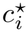 were based on stage-specific nuclear protein copy-number measurements [19]. Because these values come from different cell systems and were not collected along a single differentiation trajectory, we treated them as literature-derived constraints rather than a matched physiological parameter set. Since factor-specific synthesis rates were not available, the production capacities were set to *α*_*i*_ = *µ*_*i*_. Under this convention, *x*_*i*_ = 1 is a stationary high-expression state when self-activation is saturated; it is a normalization convention rather than a measured synthesis rate.

The parameter *K*_*i*_ is the effective half-response threshold of the normalized Hill function. It represents a concentration on the normalized scale rather than an isolated in vitro binding affinity. The *K*_*i*_ values were assigned bounded, literature-informed ranges and varied in the sensitivity analysis. Parameters without direct estimates, including *δ*_*P*_, *n, A, β, γ*, and *ϕ*, were treated explicitly as bounded modelling assumptions. Most parameters are therefore constrained by heterogeneous published data or explicit operational choices rather than fitted to a single differentiation trajectory. We use the reference values as a baseline and evaluate model behaviour across the stated parameter ranges. Their derivation and relation to biochemical affinity measurements are provided in Supplementary Section S1. Table 2 records the role, evidence, reference value, and sampled or plausible range of each parameter.

**Table 2.** Parameter roles, experimental basis, values used in the reported simulations, and sampled or plausible ranges. The table distinguishes direct measurements, literature-informed constraints, normalization assumptions, and operational choices.

| Parameter | Rule | Literature basis | Value used | Range |
|---|---|---|---|---|
| *μ*<sub>*G*<sub>2</sub></sub>, *μ*<sub>*P*</sub>, *μ*<sub>*G*<sub>1</sub></sub>, *μ*<sub>*F*</sub> | Basal protein removal | Measured or reviewed half-lives from haematopoietic and other cell systems[28, 29, 31–34] | *μ*<sub>*G*<sub>2</sub></sub> = 1; *μ*<sub>*P*</sub>/*μ*<sub>*G*<sub>2</sub></sub> = 0.0105; *μ*<sub>*G*<sub>1</sub></sub>/*μ*<sub>*G*<sub>2</sub></sub> = 0.15; *μ*<sub>*F*</sub>/*μ*<sub>*G*<sub>2</sub></sub> = 0.4 | *μ*<sub>*P*</sub>/*μ*<sub>*G*<sub>2</sub></sub> = 0.005-0.05; *μ*<sub>*G*<sub>1</sub></sub>/*μ*<sub>*G*<sub>2</sub></sub> = 0.05-0.50; *μ*<sub>*F*</sub>/*μ*<sub>*G*<sub>2</sub></sub> = 0.20-1.00 |
| *α*<sub>*i*</sub> | Normalized production capacity | Reference-state normalization; abundance anchors from quantitative proteomics[19] | *α*<sub>*i*</sub> = *μ*<sub>*i*</sub> | Fixed by convention; not independently varied |
| Model *K*<sub>*i*</sub> | Dimensionless Hill threshold | Affinity ordering[14, 35–37], reference-state scale, and bistability analysis | *K*<sub>*G*<sub>2</sub></sub> = 0.30; *K*<sub>*P*</sub> = 0.15; *K*<sub>*G*<sub>1</sub></sub> = 0.39; *K*<sub>*F*</sub> = 0.09 | *K*<sub>*G*<sub>2</sub></sub> fixed; *K*<sub>*P*</sub>/*K*<sub>*G*<sub>2</sub></sub> = 0.25-2; *K*<sub>*G*<sub>1</sub></sub>/*K*<sub>*G*<sub>2</sub></sub> = 0.5-2; *K*<sub>*F*</sub>/*K*<sub>*G*<sub>2</sub></sub> = 0.1-1 |
| *δ*<sub>*P*</sub> | Additional PU.1 removal associated with commitment | PU.1 half-life range[28, 29]; term selected to represent commitment-associated degradation or dilution | *δ*<sub>*P*</sub>/*μ*<sub>*G*<sub>2</sub></sub> = 0.045 | *δ*<sub>*P*</sub>/*μ*<sub>*G*<sub>2</sub></sub> = 0.04-0.05 |
| *n* | Shared Hill coefficient | Common response-steepness approximation; no factor-specific estimate | *n* = 2 | *n* = 1.5-3.0 |
| *A*, *β*, *γ*, *ϕ* | FLI1 pathway strength and allocation | GATA-FLI1 cooperation and co-occupancy motivate possible inputs[14, 15]; relative weights are unknown | *A*/*μ*<sub>*F*</sub> = 2.5 × 10<sup>−3</sup>; allocations listed in Table 1 | *A*/*μ*<sub>*F*</sub> = 10<sup>−4</sup>-1; *β*, *γ*, *ϕ* ≥ 0 and *β* + *γ* + *ϕ* = *A* |
| *c*<sub>*i*</sub><sup>⋆</sup> | Reference concentrations | Stage-specific nuclear copy numbers from quantitative proteomics[19] | GATA2 1,084; PU.1 40,002; GATA1 42,353; FLI1 3,877 copies/nucleus | Fixed stage-specific references |
| Cell-type cutoffs | M/E state assignment | Qualitative expression evidence[6, 7, 9, 10, 16] | *G*<sub>2</sub> ≤ 0.25, *P* ≤ 0.20, *G*<sub>1</sub> ≥ 0.50; *F* ≥ 0.75 for M and *F* ≤ 0.25 for E | Operational classification boundaries; not directly estimated |

## Results

### 3.1 M/E filtering leaves four FLI1 activation models equally admissible

To distinguish FLI1 bistability from complete M/E compatibility, we first treated *G*_1_ and *G*_2_ as fixed upstream inputs and solved for the stable steady states of FLI1. For each activation mechanism *i ∈* {G2-only, G1-only, AND, OR, BOOST}, we defined

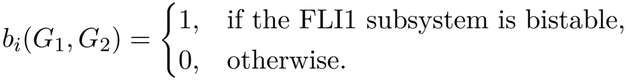

Let *N* be the total number of sampled *G*_1_-*G*_2_ points and *N*_*i*_ be the number for which *b*_*i*_ = 1. The size of the bistable domain was quantified as

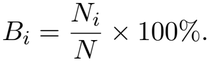

Here *B*_*i*_ is the percentage of the full scanned *G*_1_-*G*_2_ plane classified as FLI1-bistable for model *i*. The FLI1 grid calculations in this section use *n* = 2, *A/µ*_*F*_ = 0.0025, 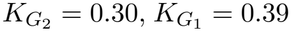, and *K*_*F*_ = 0.09. The PU.1 threshold *K*_*P*_ does not enter these one-dimensional FLI1 calculations; as shown below, the terminal PU.1 condition at the reference parameters is bounded independently of *K*_*P*_ , which is varied in the full parameter analysis in Section 3.2. The *G*_1_-*G*_2_ scan covers [0, 1.5]^2^. The upper limit exceeds 1 deliberately because normalization does not impose an upper bound on the normalized variables; expression can exceed the selected reference level. All reported spatial fractions are therefore relative to this displayed scan domain.

To verify the discriminant criterion, we also solved the steady-state cubic explicitly at every grid point and evaluated *λ*_*F*_ at each non-negative root. For the present one-dimensional equation, a positive discriminant produced two stable outer roots with *λ*_*F*_ *<* 0, separated by an unstable root with *λ*_*F*_ *>* 0. The discriminant-based and derivative-based classifications agreed at all grid points; the detailed root-wise calculation is provided in Supplementary Information, Section S2.

All five mechanisms produced a FLI1-bistable region (Fig. 2A). The resulting bistable area *B*_*i*_ was largest for AND (85.37%) and smallest for G2-only (41.49%), with intermediate values for BOOST (72.51%), OR (61.83%), and G1-only (53.94%). Let *N*_*ij*_ be the number of *G*_1_-*G*_2_ points at which models *i* and *j* give different bistability classifications, and define *D*_*ij*_ = *N*_*ij*_*/N* . The pairwise disagreement matrix in Fig. 2B showed that G2-only and G1-only were the most distinct pair, with *D*_G2,G1_ = 50.67%, whereas OR and BOOST were the closest pair, with *D*_OR,BOOST_ = 10.68%. AND and BOOST also showed substantial overlap, with *D*_AND,BOOST_ = 12.86%.

**Figure 2:**
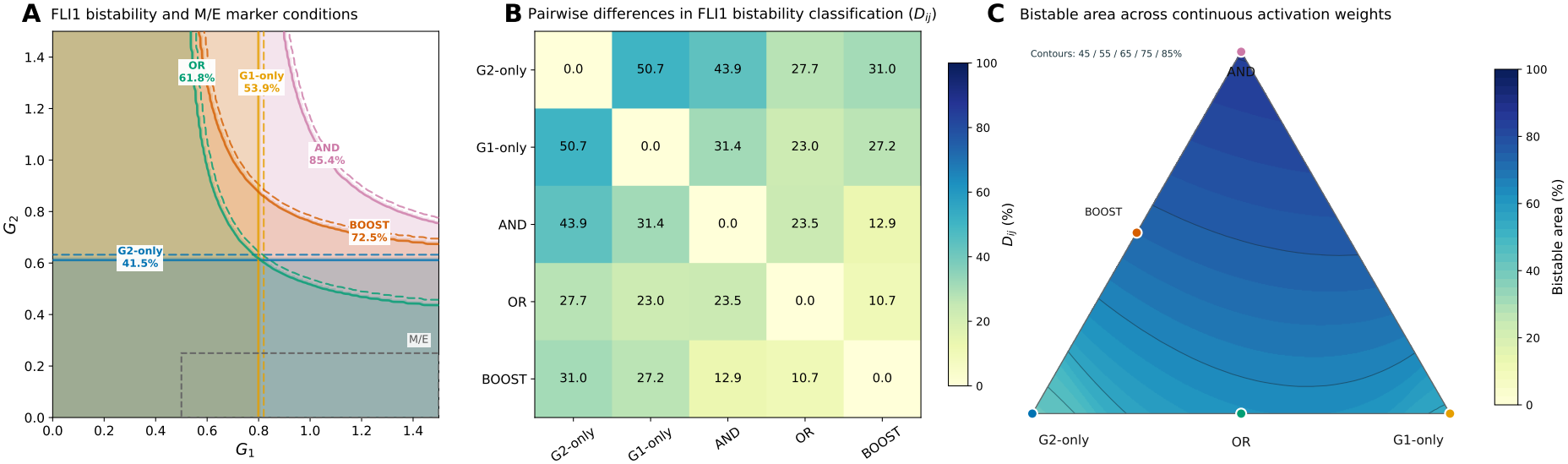
M/E filtering of FLI1 activation models. The *G*_1_-*G*_2_ plane was sampled on a uniform 241 *×* 241 grid over [0, 1.5]^2^, giving *N* = 241^2^ = 58,081 points. (A) FLI1-bistable regions for the five activation mechanisms in the *G*_1_-*G*_2_ plane. Colored fills indicate the bistable side, solid boundaries face the bistable region, and dashed boundaries face the non-bistable region. The gray dashed rectangle marks the upstream M/E-compatible region *G*_1_ *≥* 0.50 and *G*_2_ *≤* 0.25; the FLI1 branch thresholds are required in addition to this box. (B) Pairwise disagreement matrix, where *D*_*ij*_ = *N*_*ij*_*/N* and *N*_*ij*_ is the number of *G*_1_-*G*_2_ points at which models *i* and *j* give different bistability classifications. (C) Continuous normalized mixture of the three FLI1 inputs, where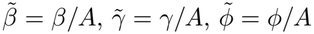, and 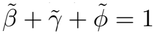 . Filled colors show the bistable area and overlaid contours show levels 45%, 55%, 65%, 75%, and 85%. The five named activation models are shown as colored markers.

To test whether these conclusions depended on prescribing five discrete mechanisms, we varied the normalized FLI1-input weights continuously on the triangular domain 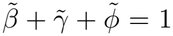(Fig. 2C). The bistable fraction changed smoothly across this continuum, and the five named mechanisms occupied connected regions rather than isolated classes. Thus, the qualitative conclusion that different activation histories overlap does not depend on the particular five discrete choices; the named mechanisms represent representative points within a broader continuous space of FLI1-input allocations. Together, the analyses in Fig. 2 show that AND provides the broadest total FLI1-bistable domain, but this result alone does not determine whether the two stable FLI1 branches satisfy the complete M/E classification.

We therefore applied the complete M/E classification criteria. A state was considered M/E-admissible only when the upstream state satisfied *G*_2_ *≤* 0.25, *P ≤* 0.20, and *G*_1_ *≥* 0.50, and when the two FLI1 branches satisfied *F*_low_ *≤* 0.25 and *F*_high_ *≥* 0.75. The PU.1 dynamics used in the model were

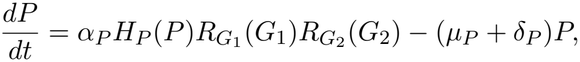

where *α*_*P*_ is the normalized PU.1 production rate, *µ*_*P*_ is its degradation rate, and *δ*_*P*_ is the additional PU.1 turnover term. At steady state,

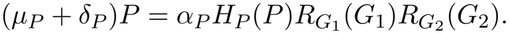

Because the activation and derepression functions satisfy 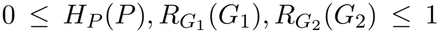, every nonnegative steady state obeys

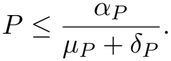

At the reference parameters, *α*_*P*_ = *µ*_*P*_ = 0.0105 and *δ*_*P*_ = 0.045, so

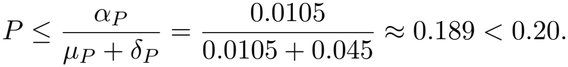

Therefore, the PU.1 condition was automatically satisfied at the terminal steady state under the high-state normalization *α*_*P*_ = *µ*_*P*_ . To quantify how much of each FLI1-bistable region satisfied the complete M/E classification criteria, let *C*_*i*_ be the number of grid points that satisfy all M/E criteria for model *i*. The second column of Table 3 reports *C*_*i*_*/N*_*i*_ *×* 100%, and the third reports *C*_*i*_*/N ×* 100%. G2-only, AND, OR, and BOOST each produced a complete M/E area of 11.37% over the full scan; their corresponding conversion fractions within the FLI1-bistable regions were 27.39%, 13.31%, 18.38%, and 15.67%, respectively. G1-only produced a complete M/E area of 3.53% and a conversion fraction of 6.54%. Thus, four activation models remained equally admissible when only the production of terminal M/E states was considered, whereas G1-only was substantially weaker. An additional calculation without FLI1 self-activation, described in Supplementary Information, Section S2 and shown in Figure S1, verified the structural requirement for a high-FLI1 M state: when *α*_*F*_ = 0 and FLI1 does not feed back to the upstream system, every stable FLI1 state satisfies *F*^*∗*^ *≤ A/µ*_*F*_ = 2.5 *×* 10^*−*3^ *<* 0.25. This excludes a stable M branch and therefore a complete M/E pair, although an E-only state can remain. This result shifts the comparison from the total size of the FLI1-bistable domain to the robustness of M/E feasibility under parameter variation.

**Table 3.** FLI1-bistable area and conversion to complete M/E states for the five activation models.

| Model | FLI1-bistable area (% of full scan) | M/E conversion (% of FLI1-bistable area) | Complete M/E area (% of full scan) |
|---|---|---|---|
| G2-only | 41.49 | 27.39 | 11.37 |
| G1-only | 53.94 | 6.54 | 3.53 |
| AND | 85.37 | 13.31 | 11.37 |
| OR | 61.83 | 18.38 | 11.37 |
| BOOST | 72.51 | 15.67 | 11.37 |

### 3.2 GATA1-dependent M/E commitment dominates parameter sensitivity and equalizes G2-only, AND, and BOOST

We next asked whether the four models that passed the M/E filter remain equally robust when the full parameter set is varied. The nine varied parameters were

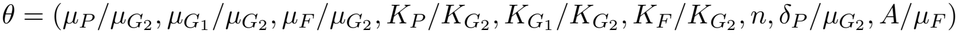

The fixed scale parameters were 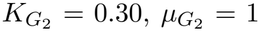 and *α*_*i*_ = *µ*_*i*_, while the FLI1 coefficients (*β, γ, ϕ*) were fixed according to each activation model. For each *θ*, we defined the M/E-feasibility indicator

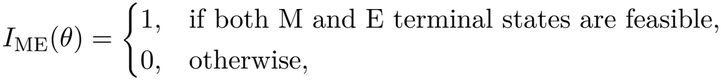

and let *N* be the total number of sampled parameter vectors and *N*_ME_ be the number for which *I*_ME_ = 1. The M/E-feasible fraction was

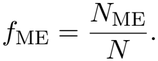

The upstream system was integrated from (*G*_2_, *P, G*_1_) = (1, 1, 0). This initial state represents a GATA2-high, PU.1-high, and GATA1-low HSC/CMP-like condition before GATA1 induction and provides a common starting point without preselecting a terminal M/E state. Starting from a terminal MEP state or an artificial high-FLI1 state would preselect the outcome, whereas other plausible progenitor states would represent a different biological question and can be tested separately as an initial-condition sensitivity analysis. A parameter vector was retained only if the integrated upstream state satisfied the M/E classification criteria and the FLI1 subsystem produced two stable branches satisfying *F*_low_ *≤* 0.25 and *F*_high_ *≥* 0.75.

We used four independent scrambled Sobol replicates, each with *N* = 1024 base points and the Saltelli extension for first- and total-order indices. The purpose of the four scrambles was to quantify sensitivity to the randomized placement of Sobol points, estimate replicate-to-replicate variance, and verify that the model ranking and parameter ranking did not depend on a single randomization. For each model, 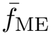 denotes the mean M/E-feasible fraction across the four scrambles. Reported intervals are 95% Student-*t* confidence intervals for this mean with three degrees of freedom. The individual replicate estimates are reported in Table S6, and the complete calculation is given in Supplementary Information, Section S3. The Scramble 1–4 min–max reports the smallest and largest observed estimates among the four scrambles and is not itself a confidence interval. The model-level mean, 95% t-CI, and Scramble 1–4 min–max are reported in Table 4. Thus, G2-only, AND, and BOOST formed an equally robust leading group, whereas OR was substantially less robust and G1-only was the weakest mechanism (Fig. 3A). The identity of the three leading models was stable across all four scrambles.

**Figure 3:**
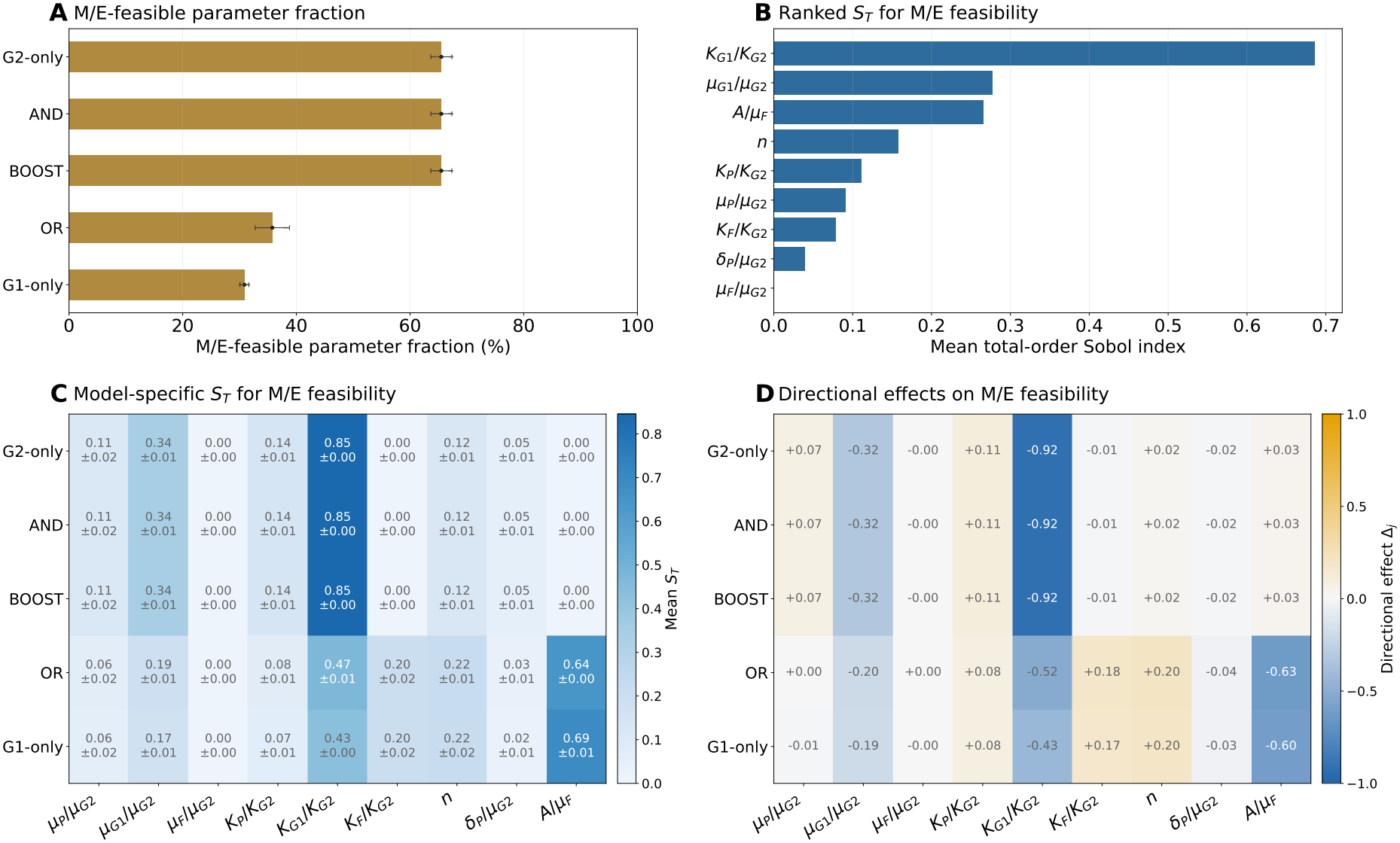
M/E-constrained parameter sensitivity. (A) Fraction of the plausible parameter space that produces both M and E terminal states. Bars show means over four independent scrambled Sobol replicates; error bars are 95% Student-*t* intervals, and horizontal ticks show replicate minima and maxima. (B) Parameters ranked by the mean Sobol total-order index *S*_T_ across the five models and four scrambles. (C) Model-specific Sobol total-order indices. Each cell gives the four-scramble mean and standard deviation. (D) Parameter ranges that favor M/E feasibility. Blue indicates that the lower part of a parameter range is more favorable, whereas yellow indicates that the upper part is more favorable. Values approaching *±*1 indicate stronger dependence on the parameter range.

**Table 4.** M/E-feasible fraction across four independent Sobol scrambles.

| Model | Mean ($\bar{f}_{\mathrm{ME}}$) | 95% t-CI | Scramble 1–4 min–max |
|---|---|---|---|
| G2-only | 65.50% | 63.66–67.35% | 64.55–67.19% |
| AND | 65.50% | 63.66–67.35% | 64.55–67.19% |
| BOOST | 65.50% | 63.66–67.35% | 64.55–67.19% |
| OR | 35.77% | 32.75–38.79% | 33.98–38.09% |
| G1-only | 30.86% | 30.09–31.63% | 30.27–31.45% |

To identify which parameters produced this ranking, we calculated total-order Sobol indices *S*_*T*_ for all nine varying parameters (Fig. 3B,C). 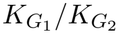was the strongest parameter overall, with a mean *S*_*T*_ of 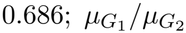 and *A/µ*_*F*_ followed with means of 0.278 and 0.266, respectively. The remaining parameters were *n* (0.158), 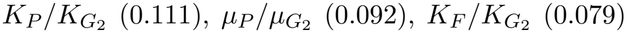, and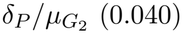; the complete ranking is reported in Table 5. The total-order Sobol index of 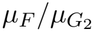 for M/E feasibility was exactly zero. Because the model uses *α*_*F*_ = *µ*_*F*_ , this parameter changes the FLI1 time scale but does not alter the terminal M/E states. In addition, FLI1 does not feed back to the upstream system. Therefore, changing 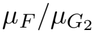 does not affect the binary M/E-feasibility outcome. The ranking was also model dependent: 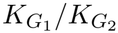dominated G2-only, AND, and BOOST, where its mean *S*_*T*_ was 0.845, whereas *A/µ*_*F*_ dominated OR and G1-only, with mean *S*_*T*_ values of 0.640 and 0.691, respectively. The first-order indices *S*_1_ were also calculated for every replicate and are reported in Supplementary Information, Section S3 and Table S7. They were not used for the primary ranking because several parameters had small direct effects but substantial total effects through interactions. Across four independent scrambles, the standard deviations of the model-specific *S*_*T*_ values in Fig. 3C were at most 0.022, indicating that the ranking was stable and not driven by a particular Sobol sample.

**Table 5.**
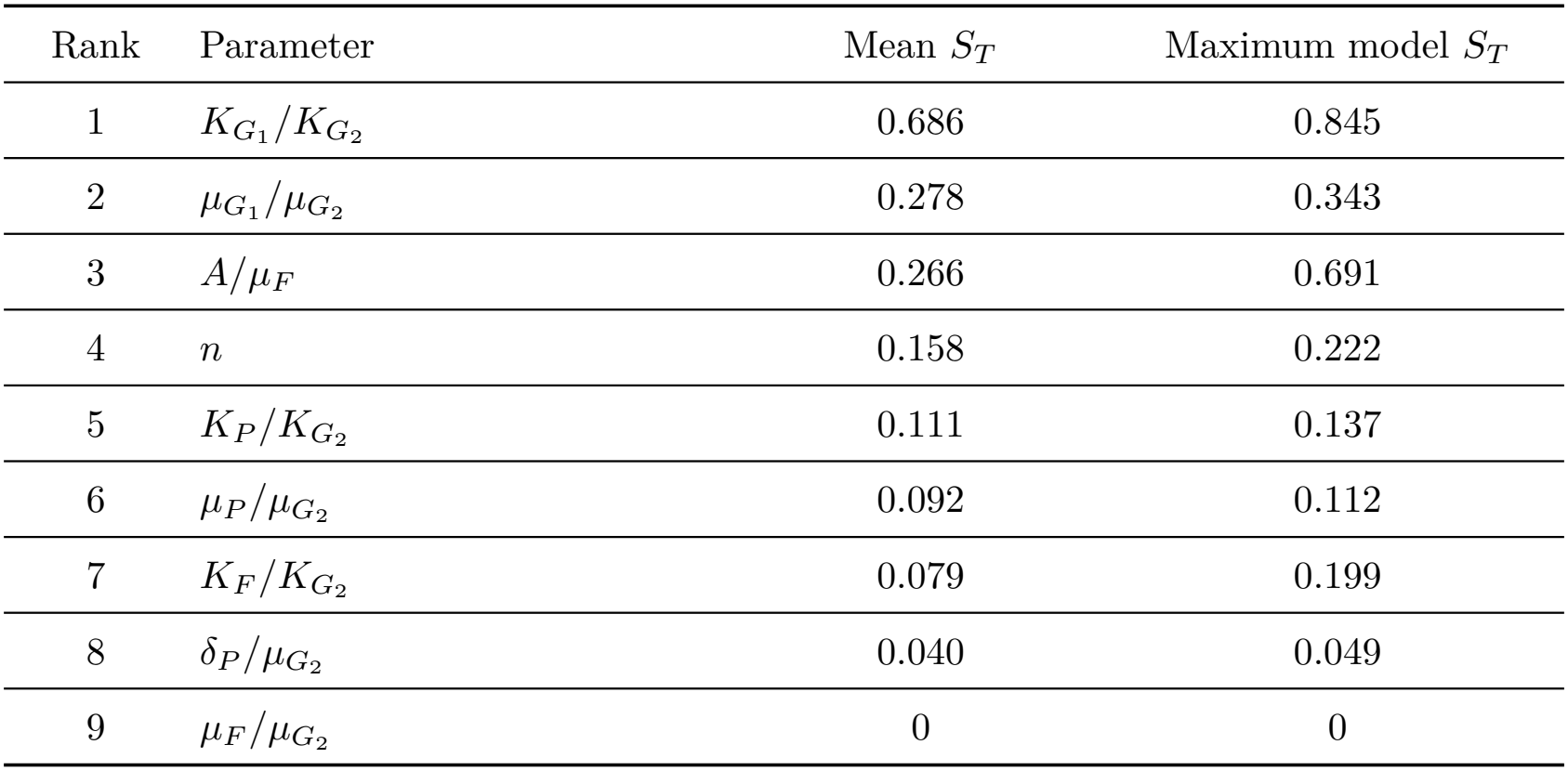
Overall Sobol parameter ranking.

| Rank | Parameter | Mean *S*<sub>*T*</sub> | Maximum model *S*<sub>*T*</sub> |
|---|---|---|---|
| 1 | *K*<sub>*G*<sub>1</sub></sub>/*K*<sub>*G*<sub>2</sub></sub> | 0.686 | 0.845 |
| 2 | *μ*<sub>*G*<sub>1</sub></sub>/*μ*<sub>*G*<sub>2</sub></sub> | 0.278 | 0.343 |
| 3 | *A*/*μ*<sub>*F*</sub> | 0.266 | 0.691 |
| 4 | *n* | 0.158 | 0.222 |
| 5 | *K*<sub>*P*</sub>/*K*<sub>*G*<sub>2</sub></sub> | 0.111 | 0.137 |
| 6 | *μ*<sub>*P*</sub>/*μ*<sub>*G*<sub>2</sub></sub> | 0.092 | 0.112 |
| 7 | *K*<sub>*F*</sub>/*K*<sub>*G*<sub>2</sub></sub> | 0.079 | 0.199 |
| 8 | *δ*<sub>*P*</sub>/*μ*<sub>*G*<sub>2</sub></sub> | 0.040 | 0.049 |
| 9 | *μ*<sub>*F*</sub>/*μ*<sub>*G*<sub>2</sub></sub> | 0 | 0 |

To determine which part of each sampled parameter range favors M/E, we compared M/E feasibility between the lower and upper quartiles of each parameter (Fig. 3D). For each parameter and model,

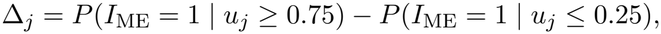

where *u*_*j*_ is the normalized parameter coordinate and the two terms compare the upper and lower quartiles over four scrambles. The model-specific parameter-range effects are reported in Supplementary Information, Section S3 and Table S8. Increasing 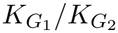strongly suppressed M/E in G2-only, AND, and BOOST (Δ *≈ −*0.925), whereas increasing *A/µ*_*F*_ suppressed M/E in OR (Δ = *−*0.626) and G1-only (Δ = *−*0.602). This difference reflects the terminal network state: after the shared M/E classification criteria are satisfied, *G*_2_ is nearly depleted. G2-only therefore loses its direct G2 input, the AND term vanishes because *G*_2_ *≈* 0, and BOOST loses both its G2 and coincidence inputs. These three mechanisms consequently depend on FLI1 self-activation to maintain the high-FLI1 stable steady state, and their robustness is controlled primarily by the upstream GATA1-dependent commitment condition. In contrast, OR and G1-only retain direct GATA1-to-FLI1 activation. Strong activation drives FLI1 into a single high-expression steady state and eliminates the low-FLI1 E state, explaining their lower M/E robustness.

The four-scramble analysis therefore acts as a parameter-feasibility and robustness filter rather than a final model-selection step. It excludes G1-only as the weakest candidate, identifies OR as a weaker alternative, and leaves G2-only, AND, and BOOST equally supported by the M/E-constrained parameter analysis. The broader total FLI1-bistable domain of AND does not translate into a larger M/E-compatible parameter region. Accordingly, parameter robustness alone cannot distinguish the three leading mechanisms; their comparison must proceed to transient activation order, FLI1 persistence, and stage-specific perturbation sensitivity within a common M/E-feasible parameter domain.

### 3.3 A narrow FLI1 commitment-threshold difference is the only residual distinction among viable activation models

To compare the three models that remained viable in Section 3.2, we retained the 2683 sampled parameter vectors *θ* that jointly satisfied the M/E classification criteria for G2-only, BOOST, and AND. Each vector was integrated as a complete four-variable system from (*G*_2_, *P, G*_1_) = (1, 1, 0). A parameter set was retained only when trajectories from a low FLI1 initial state converged to E and trajectories from a high FLI1 initial state converged to M. After requiring sustained convergence for both limits, 1341 parameter sets supported both terminal states in all three models. These 1341 paired sets were used for the dynamic comparison.

For each retained parameter set, the same upstream initial condition can lead to either E or M depending on the initial FLI1 level. Low initial FLI1 enters the E basin, whereas sufficiently high initial FLI1 enters the M basin. Therefore, these two outcomes are separated by one basin boundary. We quantified this boundary from the M side as the minimum initial FLI1 that commits to M:

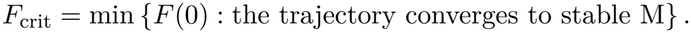

There is no separate E threshold, because the same boundary separates the M and E basins. The value of *F*_crit_ was obtained by bisection between the validated E and M limits.

The mean threshold was 0.05099 for G2-only, 0.05353 for BOOST, and 0.05532 for AND; the corresponding medians were 0.04077, 0.04224, and 0.04224 (Fig. 4A and Table S9). The comparisons were paired: at each parameter vector, the threshold of one model was compared directly with that of another model. G2-only had a strictly lower threshold than BOOST in 901 of the 1341 sets; the two thresholds were equal in the remaining 440 sets. It had a strictly lower threshold than AND in 1052 sets; the two thresholds were equal in the remaining 289 sets. No parameter showed the opposite ordering. BOOST was also lower than AND in 922 sets; the two thresholds were equal in the remaining 419 sets. This gives the weak ordering

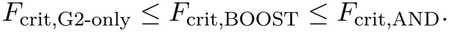

**Figure 4:**
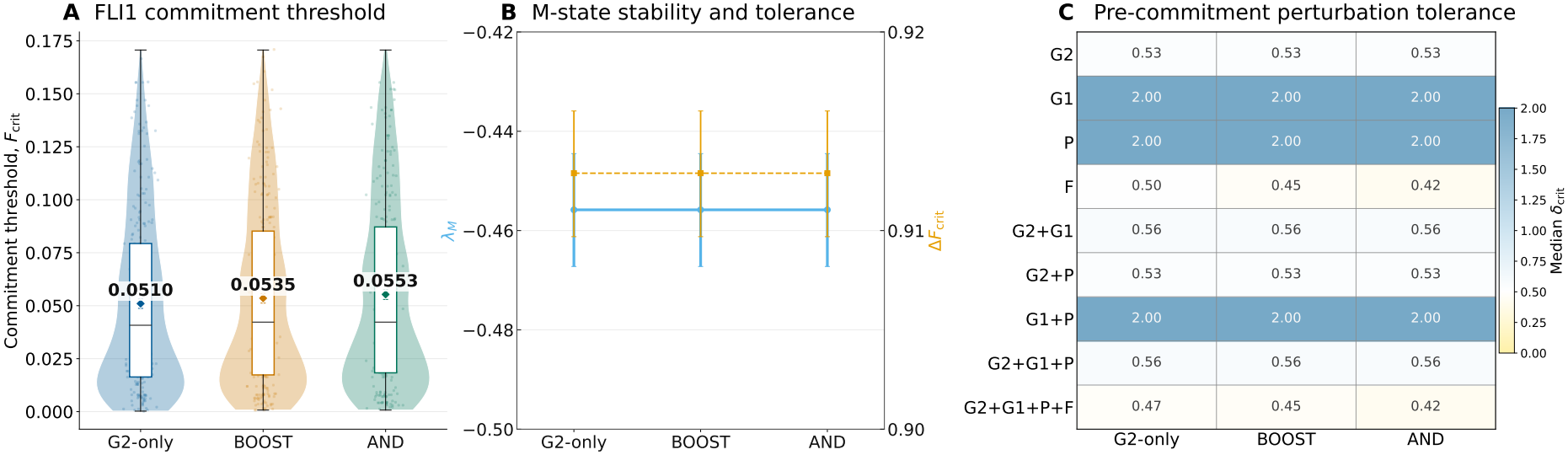
Dynamic comparison of viable FLI1 activation models. (A) Distributions of the FLI1 commitment threshold *F*_crit_ for G2-only, BOOST, and AND over the 1341 paired parameter sets. Boxes show the interquartile range, diamonds show means, and vertical bars show 95% bootstrap confidence intervals. (B) Local FLI1 stability at the mature M state, *λ*_*M*_ , and finite perturbation tolerance, Δ*F*_crit_, for the three models. The solid blue line and circular markers correspond to the left axis (*λ*_*M*_); the dashed orange line and square markers correspond to the right axis (Δ*F*_crit_). (C) Median critical dimensionless perturbation strength (*δ*_crit_) for nine pre-commitment perturbation scenarios. Each cell is the median over the 16 valid paired parameter sets retained from the initial pilot of 20. The displayed slice uses normalized onset *s* = 0.20 and pulse duration *q* = 0.60, where *q* = 0.60 corresponds to *τ* = 0.60*W*_*k*_ and *W*_*k*_ is the remaining pre-M window. G2, G1, and F were reduced, whereas P was increased. The color scale shows the median critical strength.

The difference was modest. The mean thresholds of BOOST and AND were about 5.0% and 8.5% higher than that of G2-only, respectively, and the distributions overlapped substantially.

We characterized the mature M state with two stability measures (Fig. 4B). The local FLI1 stability was quantified by

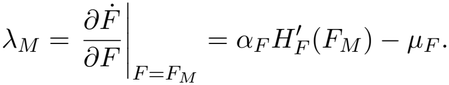

Here *λ*_M_ is the eigenvalue associated with the FLI1 direction in the full Jacobian at the M state. Because FLI1 does not regulate the upstream network, the Jacobian is block triangular, and *λ*_M_ *<* 0 describes local restoration after a small FLI1 perturbation. The upstream modes are stable separately; further details are given in Supplementary Section S4. In addition, finite perturbation tolerance was quantified by the largest instantaneous decrease in FLI1 from the M state that still returned to M:

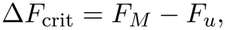

where *F*_*u*_ is the unstable FLI1 root between the E and M stable roots. Equivalently, it is the FLI1 basin-boundary value below which the trajectory enters E. A larger Δ*F*_crit_ therefore indicates greater tolerance to a finite perturbation. Across the 1341 paired sets, the three models produced identical values of both metrics for every parameter:

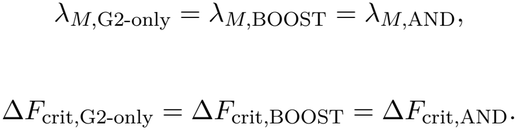

This equality follows from the mature terminal state. Once *G*_2_ is depleted, G2-only loses its direct GATA2 input, the AND product term vanishes, and BOOST loses both its G2 and coincidence inputs. All three reduce to the same FLI1 self-activation equation.

Moreover, to test whether the models differ before the M state is established, we performed an additional pre-commitment perturbation analysis (Fig. 4C; Supplementary Section S4.5). We defined *W*_*k*_ as the remaining pre-M window after *G*_2_ had begun to decline and before the reference M-entry time. A single pulse started at a fraction *s* of this window and lasted a fraction *q* of the full window, so its duration was *τ* = *qW*_*k*_. We tested onset fractions *s ∈* {0.20, 0.50, 0.80} and durations *q ∈* {0.05, 0.10, 0.20, 0.30, 0.45, 0.60}, subject to the pulse ending before M entry. We report the early, long-pulse condition *s* = 0.20, *q* = 0.60 in the main text because it ends at 0.80*W*_*k*_ and produced the lowest median critical FLI1-depletion strength among the tested onset-duration combinations; later onsets cannot sustain a *q* = 0.60 pulse before M entry. The complete scan is reported in Supplementary Section S4.5. We defined *δ*_crit_(*s, q*) as the largest dimensionless perturbation strength for which the trajectory still reached stable M. Nine scenarios targeted G2, G1, P, F, and their combinations. The upstream G2, G1, and P perturbations and their combinations produced identical critical strengths in all three models. G1 and P perturbations were generally non-limiting even at the upper tested strength. Only FLI1 depletion retained the weak threshold ordering. At *s* = 0.20 and *q* = 0.60, the median critical strengths over the 16 valid parameter sets were 0.500, 0.453, and 0.422 for G2-only, BOOST, and AND, respectively. This small difference is consistent with, and largely inherited from, the difference in *F*_crit_.

Taken together, these analyses do not identify a globally superior activation mechanism. Parameter coverage revealed an additional trade-off: among all 2683 top-three candidates, full-dynamics M/E convergence was obtained for 1341 G2-only parameters, 1498 BOOST parameters, and 1749 AND parameters. G2-only therefore had the lowest commitment threshold, whereas AND covered the broadest candidate set. The overall results show that terminal M/E phenotypes and mature-state stability are compatible with multiple FLI1 activation histories, and that a narrow commitment-threshold difference is the only residual distinction among the viable models.

## Discussion

This study examined when FLI1 is activated during the megakaryocyte–erythroid (M/E) fate decision. We constructed a four-variable ordinary differential equation model for GATA2, PU.1, GATA1, and FLI1 and compared five mechanisms that assign the input to FLI1 in different temporal orders. All five mechanisms produced stable M/E states over parts of the sampled parameter space. Parameter screening and Sobol analysis placed G2-only, AND, and BOOST in a leading group, whereas OR was less robust and G1-only was the weakest candidate. The three leading models were difficult to separate: G2-only had the lowest FLI1 commitment threshold, while AND retained the largest number of M/E-feasible parameter sets in the full-dynamics screen. No model was superior across all criteria. These results indicate that the M/E phenotype and mature-state stability do not uniquely determine the upstream activation history.

Two findings were less expected. First, the models converged at the mature M state despite their different upstream mechanisms. Once *G*_2_ was depleted, G2-only lost its direct GATA2 input, the AND product term vanished, and BOOST lost its GATA2-dependent inputs. All three therefore reduced to the same FLI1 self-activation equation. This explains why *λ*_M_ , finite perturbation tolerance, and perturbations applied after M-state establishment were effectively identical. A difference remained before commitment: G2-only had a lower *F*_crit_ than BOOST in 901 of 1341 paired sets and than AND in 1052 of 1341 sets, with no reversed comparisons. The difference was modest, but it shows that the upstream mechanism affects the route to M more than the mature state itself. Second, the apparent advantage of AND depended on the definition of the feasible region. AND had the largest total region with two stable FLI1 states. After requiring both M and E states, however, its feasible area in the *G*_1_–*G*_2_ parameter plane and the fraction of Sobol-sampled parameter sets that supported both states were the same as for G2-only and BOOST. In contrast, AND retained more M/E-feasible full-dynamics candidates. These quantities should therefore be kept distinct: the FLI1-bistable area describes where bistability can occur, M/E feasibility describes how often complete M/E states arise in the sampled parameter space, and candidate coverage describes how many M/E-compatible sets survive full-dynamics validation.

Earlier haematopoietic and cell-fate models have taken different approaches: mechanistic ODEs have been used to study steady states and bifurcations [12, 38]; Boolean networks have been used to trace reachable states and intermediate configurations[39, 40]; data-driven gene circuits have inferred interactions from time-resolved expression[41]; landscape approaches have quantified attractors and barriers between cell states[26, 27]; and multiscale models have connected intracellular regulation with epigenetic inheritance and population transitions[42]. These studies generally analyze one regulatory architecture, focusing on steady states, state transitions or parameter inference rather than comparing alternative upstream histories under a common M/E definition. Our study instead holds the same four-variable ODE fixed and compares five alternative upstream activation histories for FLI1, treating FLI1 only as a downstream output. We require complete M/E states, separate FLI1 bistability from M/E feasibility and candidate coverage, and apply pre- and post-commitment perturbations. Thus, unlike a reconstruction of a single GRN, this is a model-discrimination analysis of whether terminal M/E phenotypes retain information about the route to FLI1.

The model is deliberately limited in scope and is not intended as a complete reconstruction of the M/E GRN. FLI1 was treated as a downstream factor so that alternative upstream activation histories could be compared under a common architecture; this should not be interpreted as evidence that FLI1 never feeds back. Reported FLI1–GATA1/GATA2 interactions[43] and the broader TAL1/SCL-containing network [8, 18] provide natural extensions once they can be constrained experimentally. The self-activation terms are phenomenological, with stronger support for FLI1 self-activation in the present analysis than for equivalent PU.1 and GATA self-activation. The current model is also deterministic and cell autonomous and does not represent the cell-to-cell heterogeneity observed in myeloid progenitor populations[13], intrinsic expression noise[22, 23], cell-cycle state, spatial organisation or epigenetic memory. Parameter values were assembled from different cell systems, and the M/E cutoffs are operational definitions rather than measured boundaries. Future work should combine time-resolved protein measurements and stage-specific perturbations in the same haematopoietic system and then extend the model to include feedback, TAL1/SCL, stochastic effects, cell-cycle progression and population-level dynamics, linking the present GRN analysis to stage-structured models of irreversible differentiation[44].

## Acknowledgements

This work was supported by the National Natural Science Foundation of China (Grant No. 12401644).

## Data and code availability

The Python code and numerical simulation data are available at https://github.com/YuanxiaoGao/Fli1-timing-ME-fate.

